# Advancing gene regulatory network inference with a lightweight genomic foundation model

**DOI:** 10.64898/2026.12.02.770952

**Authors:** Bocheng Li, Kai Zhang

## Abstract

Genomic foundation models offer a powerful approach for predicting regulatory function from DNA sequence, but their comparative performance and practical utility remain difficult to assess because existing evaluations lack standardized datasets, interfaces and protocols. Here we develop RegBench, a unified framework for benchmarking and deploying genomic foundation models across diverse regulatory genomics tasks. Using RegBench, we systematically compare sequence-to-function (S2F) models with DNA language models (DLMs) and find that S2F models generally achieve higher performance, with AlphaGenome performing best overall. We further develop AlphaGemini, a compact model distilled from AlphaGenome that retains ∼92% of the its predictive performance while requiring 10× less inference time and 6.6× less memory. We then apply AlphaGemini to develop `s2fgrn`, a workflow for cell-type-resolved gene regulatory network inference from single-cell ATAC-seq or RNA-seq data. Applied to a human retinal single-cell atlas, `s2fgrn` reconstructs cell-type-specific regulatory networks, identifies distinct regulatory programs across retinal cell types and prioritizes candidate transcriptional regulators. Together, RegBench and AlphaGemini provide a unified and scalable framework for evaluating genomic foundation models and applying them to biological discovery.

## Introduction

Gene regulation is governed by the coordinated activity of transcription factors (TFs) and regulatory DNA elements across cell types and cellular states. Reconstructing these regulatory relationships is essential for interpreting non-coding genetic variation, understanding disease mechanisms and characterizing cell-type-specific biological programs^1–3^. Gene regulatory network (GRN) inference seeks to recover these relationships by connecting transcription factors to regulatory elements and their target genes. However, the task remains challenging because regulatory activity is highly context-dependent, enhancer–gene interactions can act over long genomic distances, and measurements from individual cells are sparse and noisy^4^.

Recent genomic foundation models provide a promising approach to this problem by learning sequence features associated with regulatory function. Sequence-to-function (S2F) models, such as Enformer, Borzoi and AlphaGenome, are trained to predict functional genomic measurements, including chromatin accessibility, transcriptional activity and transcription-factor binding^5–7^. In parallel, DNA language models (DLMs) learn sequence representations using self-supervised objectives and have been applied to variant-effect prediction and other downstream tasks^8–11^. Although both model classes have shown promise, their relative ability to learn transferable regulatory representations has not been systematically evaluated across diverse tasks, datasets and model architectures. Foundation models often differ substantially in their input formats, output tracks, architectures and interfaces, making direct comparisons difficult. Moreover, the computational cost of large models can become prohibitive when they are fine-tuned, repeatedly evaluated across many genomic regions or used for feature attribution. These limitations are particularly important for enhancer–target gene (E2G) prediction and single-cell GRN inference, where many candidate enhancers and cell types must be evaluated. For example, GRN inference from single-cell data requires accurate modeling of enhancer–gene relationships, efficient attribution of model predictions to candidate regulatory sequences, and aggregation of these links into cell-type-specific TF-to-target networks. Realizing this potential for GRN inference therefore demands both systematic evaluation of which model class best captures regulatory function and a scalable path from model predictions to genome-wide regulatory networks.

Here we develop RegBench, a unified framework for benchmarking and applying genomic foundation models to regulatory-genomics tasks. RegBench standardizes datasets, model interfaces, fine-tuning, feature attribution and evaluation across quantitative trait locus (QTL) effect-size prediction, causal-variant identification, E2G prediction and massively parallel reporter assay (MPRA) effect-size prediction. Using RegBench, we find that S2F models generally outperform DLMs across regulatory-genomics tasks, with AlphaGenome achieving the strongest overall performance. We further identify fine-tuning and feature-attribution strategies that improve the accuracy and efficiency of E2G prediction. To enable scalable downstream applications, we distill AlphaGenome into two compact models, AlphaGemini 1 bp and AlphaGemini 128 bp, which retain most of its predictive performance while substantially reducing computational cost. We use AlphaGemini to develop `s2fgrn`, a workflow for cell-type-resolved GRN inference from single-cell ATAC-seq or RNA-seq data. In our benchmark, `s2fgrn` produces enhancer–gene links with stronger Hi-C support than SCENIC+^12^. Applied to a human retinal cell atlas, it identifies cell-type-associated regulatory programs and candidate driver TFs. Together, RegBench and AlphaGemini provide a unified framework for evaluating and efficiently deploying genomic foundation models in regulatory genomics.

## Results

### Developing a genomic foundation model benchmarking framework

To support the evaluation and deployment of genomic foundation models, we developed a benchmarking framework tailored to common regulatory genomics tasks. We began by curating a diverse set of tasks and associated benchmark datasets, including quantitative trait locus effect-size prediction, causal-variant identification, enhancer–target gene prediction, and massively parallel reporter assay effect-size prediction. For QTL effect-size prediction, our datasets include chromatin accessibility QTLs (caQTLs), DNase sensitivity QTLs (dsQTLs), binding QTLs (bQTLs), and expression QTLs (eQTLs) across a wide range of populations, tissues, and cell types (Fig. 1a). To evaluate the ability of models to distinguish functional from non-functional variants, these datasets also incorporate candidate causal variants identified through fine-mapping.

**Fig 1.**
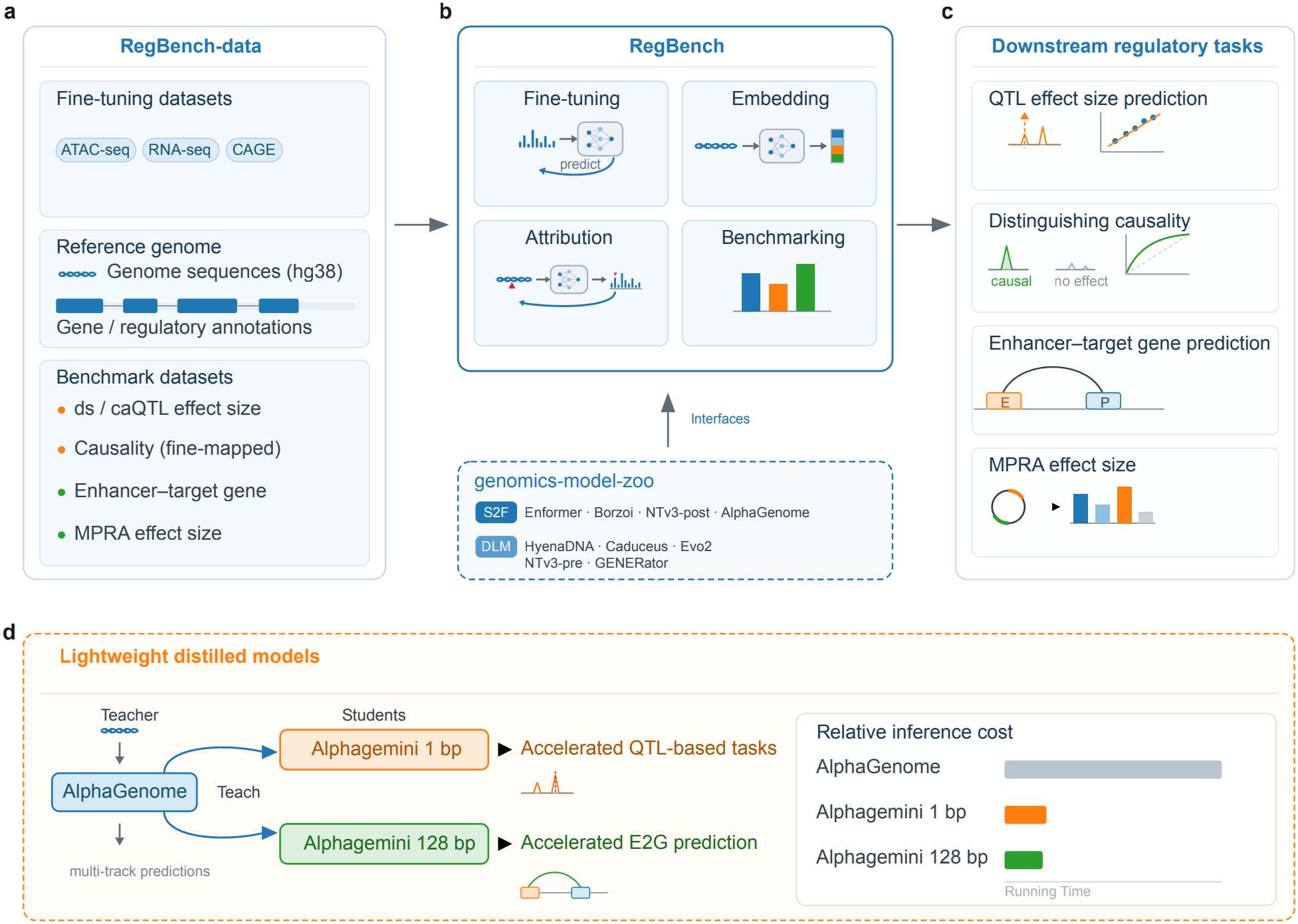
RegBench framework for evaluating and deploying genomic foundation models in regulatory genomics. **a**, RegBench-data provides datasets generated from ATAC-seq, RNA-seq and CAGE assays for task-specific fine-tuning and benchmarking, supporting quantitative trait locus (QTL) effect-size prediction, causal-variant identification, enhancer–target gene (E2G) prediction and massively parallel reporter assay (MPRA) effect-size prediction across diverse populations, tissues and cell types. **b**, RegBench provides unified interfaces for task-specific fine-tuning, sequence-embedding extraction, attribution analysis and standardized benchmarking. Through the genomics-model-zoo adapter system, the framework interfaces with representative sequence-to-function (S2F) models (Enformer, Borzoi, NTv3-post and AlphaGenome) and DNA language models (DLMs; HyenaDNA, Caduceus, Evo2, NTv3-pre and GENERator). **c**, Model performance is evaluated on the four benchmark tasks: QTL effect-size prediction, causal-variant identification, E2G prediction and MPRA effect-size prediction. **d**, AlphaGenome serves as the teacher model from which two lightweight students — AlphaGemini 1 bp and AlphaGemini 128 bp — are distilled.

Identifying the target genes of candidate enhancers remains a long-standing challenge of significant interest^4^. To address this, we curated six CRISPR-based, high-throughput enhancer screening datasets that link candidate enhancers to target genes in three cell lines (K562^1,2,13^, WTC11^14,15^, and astrocytes^16^). While CRISPR-based screens measure the *in vivo* activity of enhancers on endogenous target genes, MPRAs measure the *in vitro* activity of candidate enhancers on a reporter gene. These two approaches provide highly complementary information; MPRAs are particularly valuable for capturing the intrinsic enhancer potential of a sequence that might otherwise be repressed or silenced in a native chromatin context. Consequently, we curated three MPRA datasets across the HepG2, K562, and WTC11 cell lines to rigorously evaluate model predictions of enhancer activity^17^. The benchmark datasets, experimental assays and source publications are summarized in Supplementary Table 1.

Genomics foundation models can be broadly categorized into two families: sequence-to-function (S2F) models and DNA language models (DLMs). Because these models are developed by different laboratories with disparate architectures, evaluating and deploying them within a single framework is challenging. To overcome this lack of standardization, we engineered an adapter system capable of loading diverse genomic foundation models into a shared computational environment. We implemented adapters for representative S2F models (Enformer^5^, Borzoi^6^, NTv3-post^18^, and AlphaGenome^7^) as well as DLMs (HyenaDNA^8^, Caduceus^9^, Evo2^10^, NTv3-pre^18^, and GENERator^11^).

Finally, we developed modular interfaces for sequence embedding extraction, module fine-tuning, feature attribution analysis, and downstream prediction. The framework is implemented in Python and is organized into three core packages: “regbench-data”, “genomics-model-zoo”, and “regbench” (Fig. 1a,b). This unified architecture empowers users to seamlessly evaluate, compare, and perform feature ablation across competing foundation models.

### Sequence-to-function models capture functionally relevant sequence features

S2F models and DLMs are trained with distinct objectives. S2F models are optimized to predict functional genomic measurements, such as chromatin accessibility and transcriptional activity, whereas DLMs are primarily trained using self-supervised sequence objectives. Despite these differences, both model classes learn sequence features that encode regulatory information. We sought to evaluate the extent to which these learned features are transferable to downstream regulatory genomics tasks.

We first evaluated whether the models could predict the quantitative regulatory effects of genetic variants across six QTL datasets, which measured chromatin accessibility and protein occupancy across multiple populations and cell types (Fig. 2a,b). For these variant-based analyses, reference and alternate alleles were encoded separately, and the delta embedding (difference between alternate and reference) was used as the input representation to predict quantitative effects or to rank candidate causal variants (Fig. 2a). Our results showed that S2F models consistently achieved much higher predictive accuracy than DLMs across all datasets (average Pearson’s correlation 0.631 vs. 0.062; Fig. 2b; Supplementary Tables 2 and 3). AlphaGenome performed best across all six datasets, with Pearson’s correlations ranging from 0.575 to 0.867. This suggested that functional supervision may help in learning sequence embeddings that are transferable to downstream tasks.

**Fig 2.**
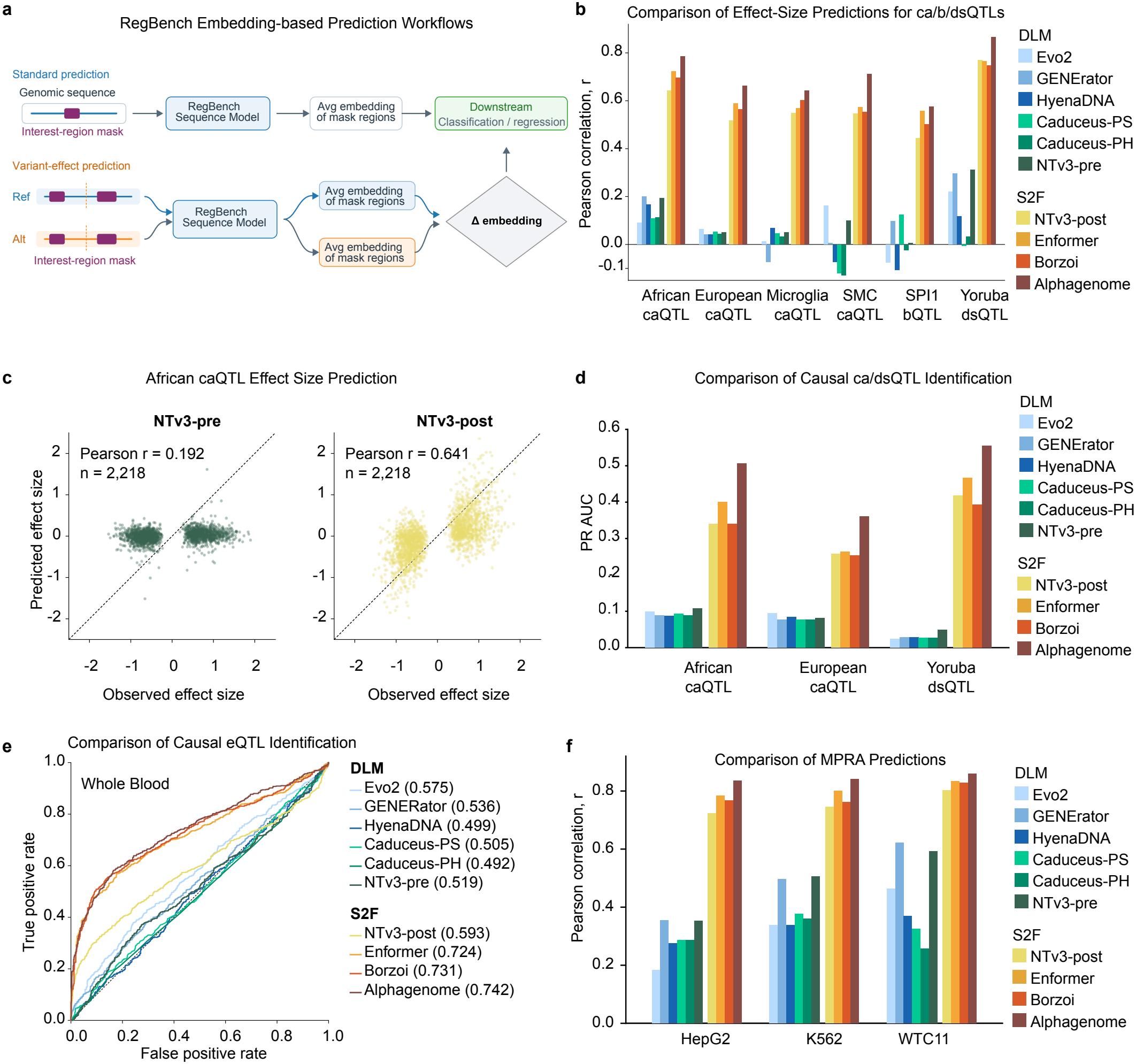
Sequence-to-function models outperform DNA language models in predicting regulatory variant effects. **a**, Schematic of two embedding-based workflows. Top: an input sequence is processed by a sequence model, pooled over an interest-region mask and passed to a RegBench predictor for classification or regression. Bottom: reference and alternative sequences are processed in parallel and their masked-average embedding difference is used to estimate variant effects. **b**, Pearson’s correlation coefficients between predicted and observed effect sizes for sequence-to-function models (Enformer, Borzoi, NTv3-post, AlphaGenome) and DNA language models (HyenaDNA, Caduceus, Evo2, NTv3-pre, GENERator) across six datasets: African caQTL, European caQTL, Microglia caQTL, SMC caQTL, SPI1 bQTL and Yoruba dsQTL. **c**, Observed versus predicted African caQTL effect sizes for NTv3-pre and NTv3-post (n = 2,218 variants). **d**, Precision–recall AUC for causal-variant identification by the same model panel across African caQTL, European caQTL and Yoruba dsQTL datasets. **e**, Receiver operating characteristic curves for causal eQTL identification in whole blood sample. f, Pearson’s correlations for MPRA effect-size prediction in HepG2, K562 and WTC11 cells.

To explicitly isolate the impact of functional supervision, we compared two models with identical architectures but different optimization strategies: NTv3-pre (trained solely with a self-supervised sequence objective) and NTv3-post (fine-tuned on NTv3-pre by predicting functional genomic tracks). On the African caQTL dataset, functional supervision increased the Pearson’s correlation from 0.192 (NTv3-pre) to 0.641 (NTv3-post) (Fig. 2c). This stark contrast supports that functional supervision significantly improves the transferability of sequence embeddings for downstream tasks.

Next, we assessed the models’ ability to distinguish causal from non-causal regulatory variants, a task essential for understanding the genetic basis of complex traits and diseases. We curated candidate causal and non-causal variants from fine-mapped QTL datasets, and trained a classifier to predict binary labels (causal vs. non-causal) using the delta embeddings as input features. We first performed the benchmarking using chromatin-accessibility QTL datasets, and it showed that S2F models consistently outperformed DLMs in predicting causal variants (average precision–recall area under the curve (PRAUC) 0.380 vs 0.069; Fig. 2d; Supplementary Tables 2 and 4). This was further confirmed by benchmarking on the eQTL dataset where S2F models again achieved higher area under the receiver operating characteristic curve (AUROC) values (0.593 to 0.742) than DLMs (0.492 to 0.575) (Fig. 2e; Supplementary Table 5). In both benchmarks, AlphaGenome achieved the highest PRAUC and AUROC values, followed by Enformer and Borzoi.

MPRAs offer a high-throughput, controlled approach for measuring how underlying DNA sequences drive enhancer activity. We therefore evaluated the ability of S2F models and DLMs to predict enhancer activity from nucleotide sequences using MPRA datasets. In this setup, candidate enhancer sequences plus flanking sequences were processed by the model, and the resulting embeddings were pooled over sequences of interest and passed to a regressor. Models were evaluated based on their ability to predict the observed effect sizes of MPRA datasets performed in three cell lines: HepG2, K562 and WTC11. Consistent with the QTL analyses, S2F models achieved higher predictive correlations than DLMs in all three cell types. DLM correlations ranged from 0.183 to 0.621, whereas S2F correlations ranged from 0.724 to 0.860 (Fig. 2f; Supplementary Tables 2 and 6).

Overall, AlphaGenome consistently achieved the highest predictive accuracy across all tasks, followed by Enformer and Borzoi. DLMs exhibited more variable performance, though NTv3-pre and GENERator generally outperformed Evo2, HyenaDNA, and Caduceus. Interestingly, despite having more parameters and being trained on a larger dataset, Borzoi rarely outperformed Enformer in the evaluated tasks. This suggests that data quality and the choice of training objective may be more critical than model size for learning transferable sequence embeddings. Together, these results demonstrate that embeddings learned through functional genomic prediction objectives transfer much more effectively to regulatory genomics tasks than those learned solely through self-supervised sequence modeling.

### Systematic evaluation of fine-tuning, feature attribution, and foundation models for enhancer–target gene prediction

Accurately linking enhancers to their target genes is critical for understanding gene regulation and the functional impact of non-coding variants. However, predicting enhancer–target gene links remains challenging due to the complex, context-dependent nature of these interactions. Here, we systematically evaluated genomic foundation models for identifying candidate enhancers and linking them to target genes, as well as assessing the impact of various fine-tuning strategies and feature attribution algorithms for E2G inference (Fig. 3a). We focused on S2F models, as they consistently outperformed DLMs in preceding analyses and have demonstrated excellent E2G predictive performance in the literature^5–7^.

**Fig 3.**
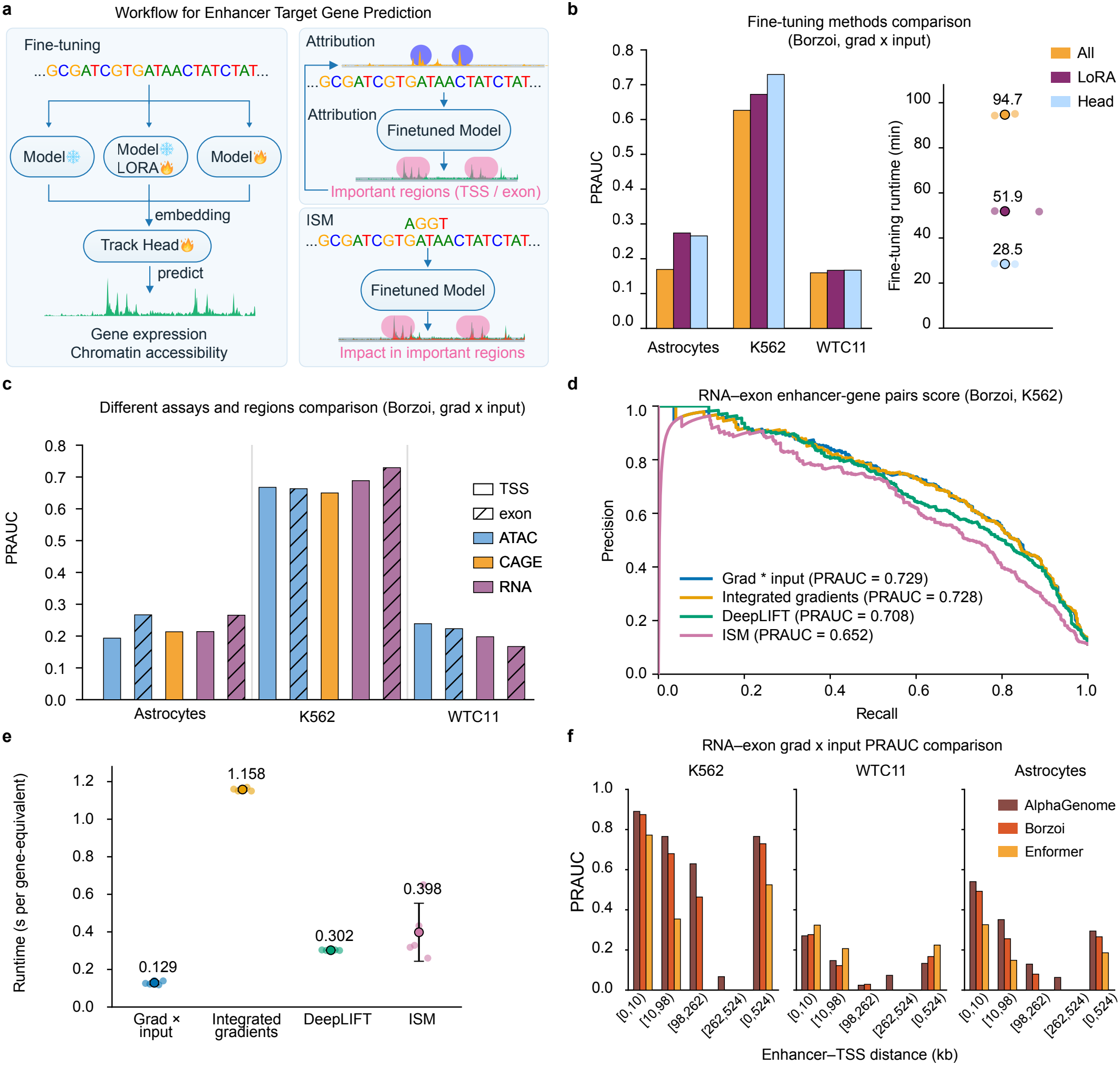
Benchmarking fine-tuning, feature attribution, and foundation models for enhancer–target gene prediction. **a**, Schematic of the enhancer–target gene (E2G) prediction workflow using model attribution. A fine-tuned sequence model with a track head predicts gene-expression and chromatin-accessibility tracks. Attribution scores or in-silico mutagenesis (ISM) perturbation effects are computed at input nucleotides, enabling identification of candidate regulatory regions. **b**, PRAUC for E2G prediction in Astrocytes, K562, and WTC11 cells (left axis) across three fine-tuning strategies: full-model (All), low-rank adaptation (LoRA), and prediction-head-only (Head). Borzoi with gradient x input (GI) attribution is used throughout. Runtime of the same strategies is shown on the right axis. **c**, PRAUC for E2G prediction across two crossed factors — genomic regions (TSSs and exons) and assays (ATAC-seq, RNA-seq, and CAGE) — in Astrocytes, K562, and WTC11 cells. **d**, Precision–recall curves of four feature attribution methods: GI, ISM, DeepLIFT, and integrated gradients. Experiments were performed using exonic signals from RNA-seq tracks in K562 cells. **e**, Dotplot of attribution runtime, normalized per gene-equivalent, for the same four methods. **f**, Comparison of three foundation models for E2G prediction, stratified by enhancer–TSS distance bins in Astrocytes, K562, and WTC11 cells. GI attribution is used on RNA-exon tracks.

We first assessed the impact of fine-tuning strategies on E2G prediction using Borzoi as a representative S2F model. Borzoi shares architectural similarities with both Enformer and AlphaGenome but is more computationally efficient than AlphaGenome, allowing us to conduct extensive benchmarking analyses. We compared three approaches: full-model fine-tuning (All), low-rank adaptation (LoRA, which freezes original weights and trains lightweight adapter matrices), and head-only fine-tuning (Head, which adds and trains only a specialized prediction head). As shown in Fig. 3b, full-model fine-tuning proved consistently inferior. It yielded the lowest PRAUC across all three cell types, likely due to catastrophic forgetting of the model’s pretrained regulatory patterns^19^. Furthermore, this approach required the longest training time. Conversely, LoRA and head-only fine-tuning achieved comparable, superior performance, with the head-only strategy offering a slight edge in the K562 dataset. Because head-only fine-tuning is also the most computationally efficient, we recommend it as the optimal strategy for E2G prediction.

For Enformer, full-model fine-tuning on RNA-seq signals improved E2G prediction in K562, whereas performance across other evaluated cell types was comparable to or lower than that of the un-fine-tuned baseline (Supplementary Fig. 1d). A corresponding improvement in K562 was not observed with ATAC-seq signals (Supplementary Fig. 1e). This gain may reflect the acquisition of expression-related information beyond transcription start sites that was underrepresented during pretraining, which lacked RNA-seq targets. In contrast, for models such as Borzoi and AlphaGenome—whose pretraining already incorporates a broader spectrum of functional targets—full-model fine-tuning may offer limited additional benefit. Together, these observations highlight the value of RNA-seq supervision for learning regulatory interactions in S2F models.

Different functional genomic assays capture distinct biological dimensions of regulatory activity. Consequently, both the choice of assay and the specific genomic context used for signal measurement – such as focusing strictly on the transcription start site (TSS) versus aggregating signals across broader exonic regions – can significantly influence the accuracy of E2G predictions. To systematically evaluate these variables, we compared the predictive performance of various assay and target-region combinations (Fig. 3c). We found that leveraging exonic signals generally yielded slightly better performance than restricting measurements to the TSS. This improvement was consistent for both RNA-seq and ATAC-seq, likely because broader exonic regions provide a more comprehensive and stable readout of overall gene activity. Note that this finding does not apply to CAGE data, as it is inherently designed to map transcription initiation specifically at the TSS. When comparing the assays themselves, RNA-seq and ATAC-seq demonstrated highly comparable performance: RNA-seq provided a marginal advantage in K562 cells, whereas ATAC-seq performed slightly better in WTC11 cells. Notably, both RNA-seq and ATAC-seq consistently outperformed CAGE across all three evaluated cell types. We further compared assay and target-region combinations using Enformer and observed relatively small performance differences among combinations within each cell type (Supplementary Fig. 1a–c). The absence of RNA-seq targets during Enformer pretraining may limit its representation of expression-related information across gene bodies, whereas CAGE supervision may favor signals around transcription start sites. Nevertheless, RNA-seq signals aggregated over exonic regions remain a suitable target for E2G prediction. Based on these findings, we designated exonic signals as our primary target region. We selected RNA-seq as the primary functional assay for all subsequent E2G prediction experiments. ATAC-seq served as a highly effective alternative when RNA-seq data were limited or unavailable.

Feature attribution methods are essential for interpreting S2F models, as they assign functional importance scores to specific regulatory sequences, effectively translating complex neural network representations into quantifiable enhancer-target links. To determine the most effective approach, we systematically compared four widely used methods: gradient × input (GI), integrated gradients^20^, DeepLIFT^21^, and *in silico* mutagenesis (ISM) (Fig. 3d). Our evaluation revealed that gradient-based techniques consistently yielded superior predictive accuracy compared to the perturbation-based ISM approach. Specifically, GI and integrated gradients achieved the highest overall performance, demonstrating nearly identical PRAUC scores of 0.729 and 0.728, respectively. DeepLIFT followed closely with a PRAUC of 0.708. In contrast, ISM proved less effective for this specific prediction task, resulting in a notably lower PRAUC of 0.652.

We next measured the runtime of each feature attribution algorithm, noting that their computational costs scale differently based on their underlying mechanics. Gradient-based methods (GI, integrated gradients, and DeepLIFT) compute attribution scores for all enhancers within a given context window simultaneously via a single forward and backward pass. Therefore, their average runtime per enhancer is highly dependent on the density of candidate enhancers within that window. In contrast, ISM sequentially evaluates each individual enhancer through multiple forward passes, making its runtime per enhancer independent of context window density. Because the number of candidate enhancers varies widely across different genes, we established a standardized metric – a conservative estimate of five enhancers per gene – to normalize these runtimes for a fair comparison. Under these conditions, GI was the fastest approach (0.129 s per gene-equivalent), followed by DeepLIFT (0.302 s), ISM (0.398 s), and integrated gradients (1.158 s) (Fig. 3e). However, it is important to note a distinct structural advantage of ISM: a single ISM run inherently generates attribution scores for all independent output heads simultaneously. Gradient-based methods, by contrast, can only compute scores for one output head at a time. Consequently, while gradient-based methods are generally faster for single-task predictions, ISM may become significantly more efficient when evaluating hundreds of cell types concurrently, particularly for target genes associated with relatively few candidate enhancers.

Having established an optimal analytical pipeline, we then benchmarked the E2G prediction capabilities of three leading S2F foundation models: AlphaGenome, Borzoi, and Enformer (Fig. 3f; Supplementary Table 7). Across the K562, WTC11, and astrocyte datasets, AlphaGenome generally demonstrated superior predictive performance compared to both Borzoi and Enformer, with the notable exception of the WTC11 cell line, where Enformer maintained a slight advantage. Importantly, this relative performance hierarchy remained robust irrespective of the linear genomic distance between the candidate enhancer and the target gene. However, absolute predictive accuracy steadily declined across all three models as the enhancer–TSS distance increased. This universal attenuation in performance underscores a critical limitation in the field, highlighting that current genomic foundation models still struggle to accurately capture complex, long-range regulatory interactions.

### Distillation of AlphaGenome for scalable inference

Given AlphaGenome’s state-of-the-art performance in linking enhancers to target genes, we sought to apply it to construct GRNs, which have broad applications in understanding gene regulation and disease mechanisms. However, running AlphaGenome on large genomic windows incurs prohibitive computational costs, particularly for tasks requiring repeated inference and feature attribution across many candidate enhancers. Furthermore, AlphaGenome requires substantial GPU memory, limiting its accessibility and scalability. To address this, we distilled AlphaGenome into smaller, more efficient models that retain its predictive power while minimizing computational demands.

We distilled AlphaGenome’s multi-track predictions into two compact student models: AlphaGemini 1 bp and AlphaGemini 128 bp (Fig. 4a). Both student models utilize a Borzoi transformer backbone with a resolution-specific output head. While the teacher model (AlphaGenome) predicts genomic tracks at base-pair resolution, enhancer-gene contacts typically operate at coarser resolutions. We reasoned that a 128-bp resolution student might offer sufficient accuracy while further reducing computational costs. Thus, we trained both a 1-bp and a 128-bp resolution student to systematically evaluate the trade-off between computational efficiency and predictive accuracy.

**Fig 4.**
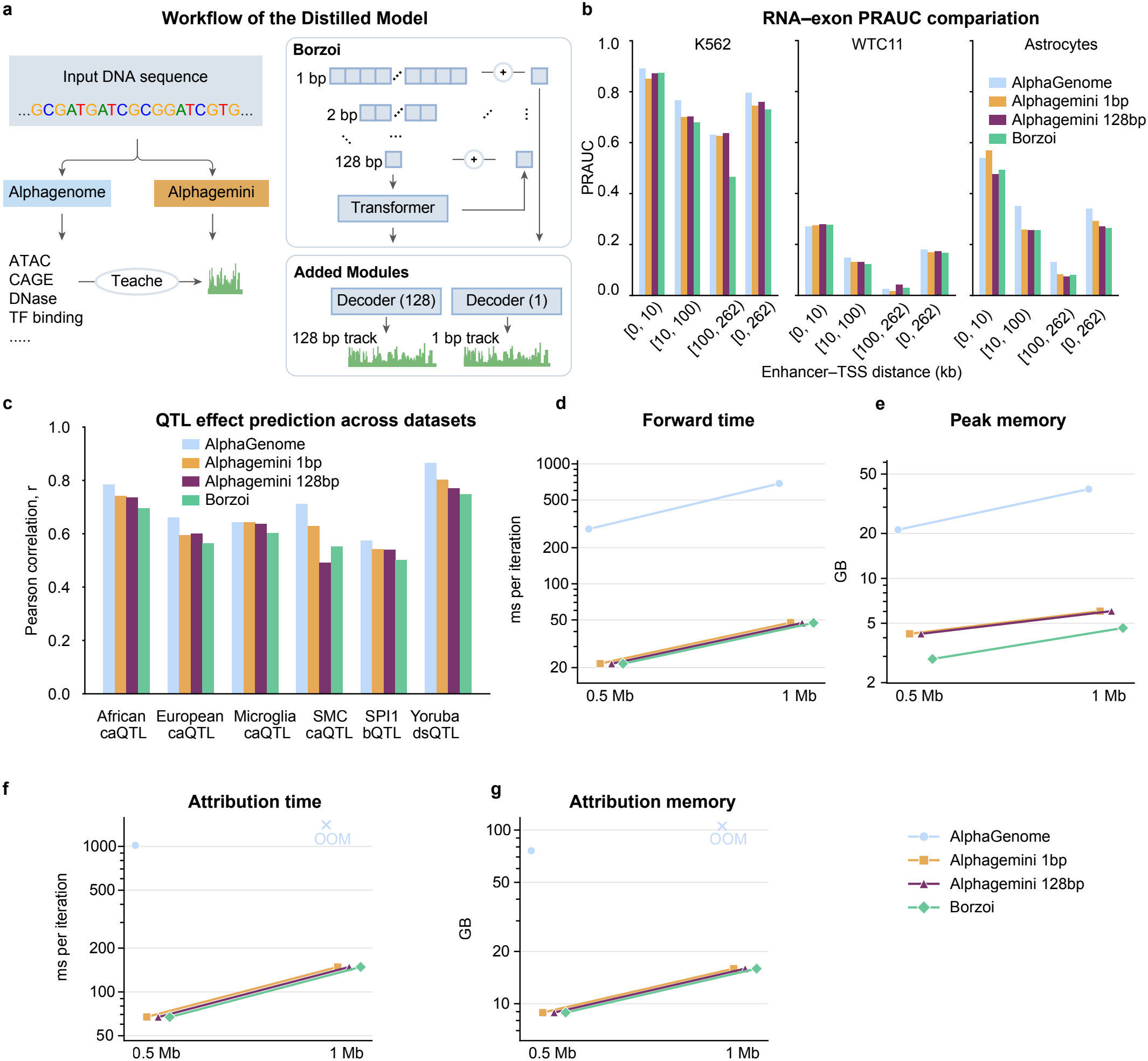
Distilling AlphaGenome preserves accuracy at a fraction of the compute. **a**, Schematic of the distillation workflow. An input DNA sequence is processed in parallel by AlphaGenome (teacher) and AlphaGemini (student). The teacher emits multi-track predictions — ATAC-seq, CAGE, DNase-seq and TF-binding — that supervise the student. AlphaGemini reuses a Borzoi transformer backbone with two added resolution-specific decoders: a 128-bp decoder for track-level outputs and a 1-bp decoder for base-resolution outputs. **b**, Barplot of RNA-exon PRAUC for enhancer-to-gene (E2G) prediction across K562, WTC11 and Astrocytes, comparing AlphaGenome, AlphaGemini (1 bp), AlphaGemini (128 bp) and the Borzoi baseline, stratified by enhancer–TSS distance bins of 0–10 kb, 10–100 kb, 100–262 kb and 0–262 kb (all bins combined). **c**, Barplot of Pearson’s correlation for QTL effect-size prediction of the four models across six datasets: African-ancestry caQTL, European-ancestry caQTL, Microglia caQTL, SMC caQTL, SPI1 bQTL and Yoruba dsQTL. **d**,**e**, Forward-pass runtime in ms per iteration (**d**) and peak GPU memory in GB (**e**) for the four models on 0.5-Mb and 1-Mb input sequences. **f**,**g**, Attribution runtime in ms per iteration (**f**) and peak memory in GB (**g**) for the same four models. AlphaGenome exceeds device memory at 1-Mb input (×, out-of-memory).

Both distilled models outperform the baseline Borzoi model in E2G prediction across K562, WTC11, and astrocyte cell lines (Fig. 4b; Supplementary Table 8). The average PRAUCs for AlphaGemini 1 bp and 128 bp were 0.403 and 0.402, respectively, compared to 0.387 for Borzoi. These scores achieve 91.5-91.8% of the teacher model’s performance (AlphaGenome PRAUC: 0.439). We observed a similar trend for QTL effect size prediction (Fig. 4c; Supplementary Table 8). The average Pearson’s correlations for AlphaGemini 1 bp and 128 bp were 0.659 and 0.630, respectively, outperforming Borzoi (0.611) while sacrificing less than 10% of the teacher model’s accuracy (0.707).

Beyond predictive performance, the distilled models offer substantial improvements in computational efficiency (Fig. 4d,e). For a 1 Mb input sequence, AlphaGenome takes ten times longer to complete a forward pass and consumes 6.6 times more peak memory (approximately 39 GB) than the distilled models. Because feature attribution requires significantly more GPU memory, AlphaGenome exceeded the capacity of a standard 80 GB A800 GPU for a 1 Mb input, whereas both distilled models remained computationally tractable. Even at a shorter 0.5 Mb input length, AlphaGenome’s attribution time was over 15 times longer than that of the distilled models, with peak memory usage reaching 76 GB – eight times higher than the distilled counterparts (Fig. 4f,g; Supplementary Table 8). Together, these results demonstrate that the distilled models retain the vast majority of AlphaGenome’s predictive power while drastically reducing computational overhead, making them highly practical for large-scale regulatory scoring and GRN inference.

### Cell-type-resolved gene regulatory network inference using AlphaGemini

Having established that AlphaGemini retains the predictive performance of AlphaGenome at a fraction of the computational cost, we next asked whether it could support cell-type-resolved GRN inference from single-cell data. To this end, we implemented `s2fgrn` (sequence-to-function GRN), an end-to-end workflow that takes single-cell RNA-seq or ATAC-seq BAM or fragment files as input, converts them into cell-type-specific genomic tracks, and fine-tunes AlphaGemini to predict these regulatory signals (Fig. 5a). The fine-tuned model is then used to identify candidate enhancers through GI attribution or FastISM perturbation (Fig. 5b). Candidate enhancers are linked to target genes, while transcription-factor (TF) binding sites are predicted using a position-weight-matrix (PWM) library. Finally, cell-type-specific GRNs are constructed by linking TFs to their predicted target genes through the identified enhancers.

**Fig 5.**
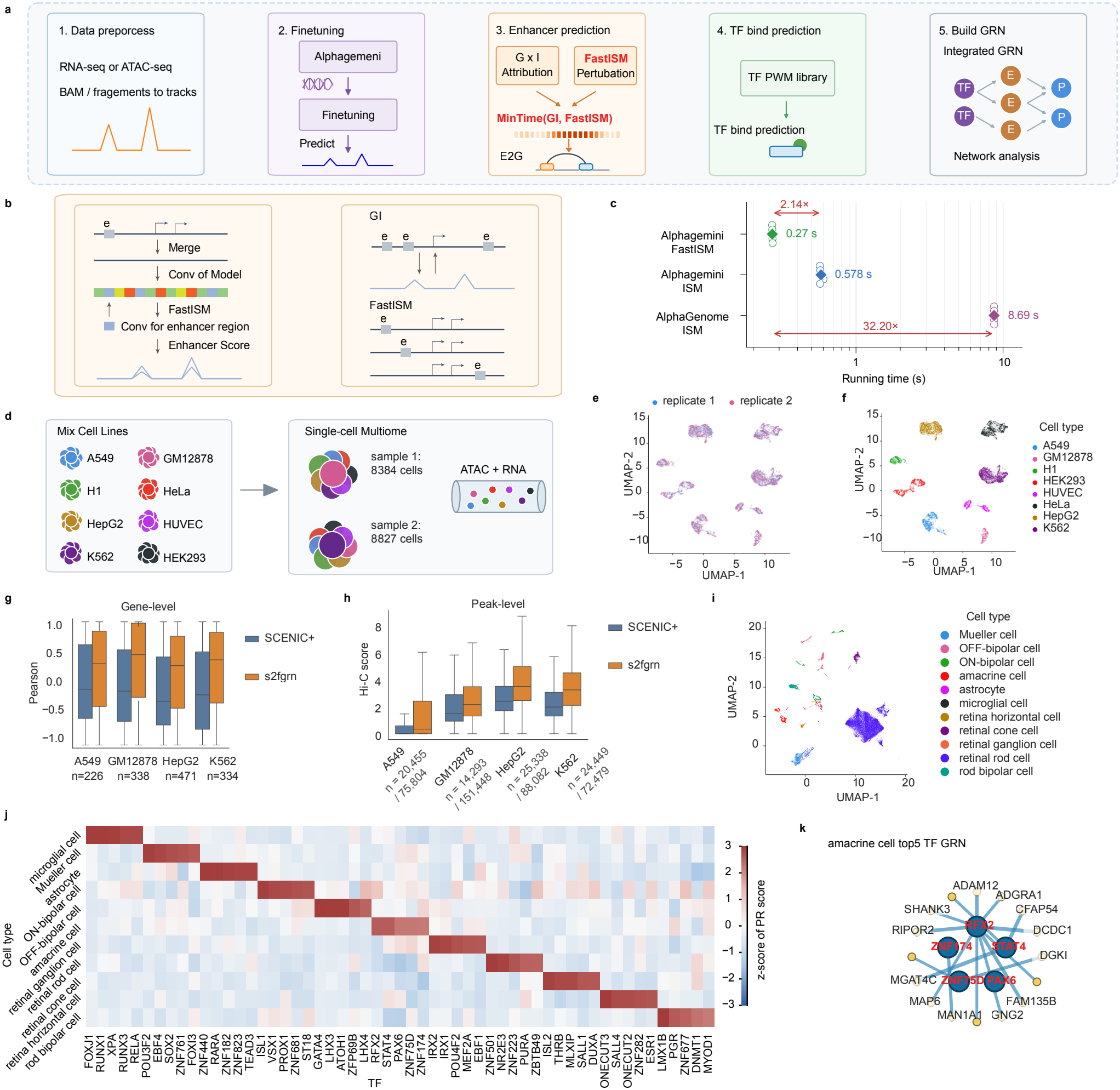
Leveraging lightweight genomic foundation models in gene regulatory network inference. **a**, Schematic of AlphaGemini-based gene regulatory network (GRN) inference workflow. Single-cell RNA-seq or single-cell ATAC-seq BAM/fragment files are converted into genomic tracks, which are used to fine-tune AlphaGemini. Candidate enhancers are identified through feature attribution. Transcription factor (TF) binding sites are then predicted and linked to target genes. **b**, Schematic comparison of gradient x input (GI) attribution and FastISM perturbation for calculating enhancer scores from sequence-model outputs. **c**, Comparison of prediction time for AlphaGemini with FastISM, AlphaGemini with ISM and AlphaGenome with ISM. **d**, Experimental procedures for generating the mixed-cell-line single-cell multiome dataset. Eight cell lines, A549, GM12878, H1, HeLa, HepG2, HUVEC, K562 and HEK293, are mixed together and processed using single-cell multiome (RNA + ATAC) sequencing. **e**,**f**, UMAP embeddings of cells colored by replicate (**e**) or cell type (**f**). **g**,**h**, Boxplots showing gene-level prediction scores (**g**) with Hi-C contacts and Hi-C contact scores for predicted peak–gene pairs (**h**) across A549, GM12878, HepG2 and K562 cells. **i**, UMAP embedding of retinal single-cell profiles colored by annotated cell type. **j**, Heatmap showing PageRank scores across retinal cell types and genes. **k**, An example gene regulatory network centered on the top five transcription factors in amacrine cells.

To make repeated enhancer scoring tractable at genome scale, we developed two complementary modifications to ISM. Conventional ISM requires a separate full-model prediction for every enhancer–gene pair, so its cost increases with both the number of candidate enhancers and the number of target genes. First, we reduced the number of required predictions by grouping genes with nearby transcription start sites (TSSs) into shared genomic regions. Across the ∼20,000 protein-coding genes in the human genome, this grouping yielded 6,129 regions and accelerated ISM predictions approximately threefold. Second, we profiled the forward-pass time of the embedding, attention and prediction-head components of AlphaGemini 128 bp and found that the convolutional embedding module accounted for the largest share of inference time, making it the main computational bottleneck (Supplementary Fig. 2). We therefore utilized FastISM^22^ to further reduce the cost of each prediction. FastISM recomputes sequence embeddings only within the receptive-field interval affected by the perturbed enhancer, rather than processing the entire input sequence. The measured prediction times were 0.27 s for AlphaGemini with FastISM, 0.578 s for AlphaGemini with conventional ISM and 8.69 s for AlphaGenome with ISM (Fig. 5c). With FastISM, enhancer prediction by AlphaGemini is more than 32-fold faster than AlphaGenome, providing a practical strategy for identifying candidate enhancers across large single-cell datasets.

GI provides a complementary alternative: it scores all candidate enhancers for one output track using a single forward and backward pass, but must be repeated for each output track or cell type. Thus, GI is generally advantageous when relatively few cell types or output tracks are analyzed, particularly when many candidate enhancers must be scored. FastISM becomes more competitive as the number of cell types increases because one perturbation run produces scores for all output tracks simultaneously. We therefore provide a runtime-selection utility that chooses between GI and FastISM based on the numbers of candidate enhancers and cell types.

To test the accuracy of `s2fgrn`, we created a benchmarking dataset by mixing eight cell lines (A549, GM12878, H1, HeLa, HepG2, HUVEC, K562 and HEK293) and profiling them with single-cell multiome sequencing (joint ATAC and RNA) (Fig. 5d). After quality control, we retained 8,384 and 8,827 cells from two replicates, respectively (Fig. 5e). We compared the gene expression profiles of individual cells to reference bulk RNA-seq data from the ENCODE project, and assigned cell-line labels to each cell based on the highest correlation with the reference profiles. In Fig. 5f, the UMAP embedding shows that cells from different cell lines are well separated. In addition, several cell lines show further heterogeneity, which may reflect subpopulations or cell-cycle effects.

We applied `s2fgrn` and SCENIC+ to the mixed-cell-line dataset and inferred cell-type-specific GRNs for each of the eight cell lines. As ground-truth enhancer–gene links are not available, we evaluated the predicted links using high-quality Hi-C contact data of four cell lines (A549, GM12878, HepG2, and K562) from the ENCODE project. We first asked for each gene whether the predicted enhancer–gene links were supported by Hi-C contacts. To make the comparison fair, we restricted the analysis to enhancer–gene links shared by the two methods. For each gene, we calculated the Pearson’s correlation between the predicted enhancer–gene interaction scores and Hi-C contact strengths. In Fig. 5g, `s2fgrn` achieved higher correlations with Hi-C contacts than SCENIC+ across all four cell lines. We next examined each predicted enhancer–gene link individually and asked whether it was supported by Hi-C contacts. In Fig. 5h, we showed that the enhancer–gene links predicted by `s2fgrn` had higher Hi-C contact scores than those predicted by SCENIC+ across all four cell lines, despite `s2fgrn` predicting substantially more links – an average of 96,953 versus 21,133 links, respectively. Together, this benchmark indicates that `s2fgrn` predicts enhancer–gene interactions more effectively than SCENIC+.

We next sought to apply `s2fgrn` to single-cell ATAC-seq data from the human retina to dissect the regulatory programs from distinct cell types^23^. We first clustered the cells, annotated the clusters based on known marker genes, and identified eleven cell types: Müller, ON- and OFF-bipolar, amacrine, astrocyte, microglial, horizontal, cone, ganglion, rod and rod-bipolar cells (Fig. 5i). Using the ATAC-seq profiles from these populations, we constructed a cell-type-specific regulatory network using `s2fgrn`. We characterized the topology of the regulatory networks by examining the numbers of candidate enhancers linked to each gene, genes linked to each enhancer, enhancers associated with each TF and TFs associated with each enhancer, together with enhancer–TSS distance distributions (Supplementary Fig. 3a–f). Overall, these distributions were broadly consistent with the expected organization of cis-regulatory networks, supporting the biological plausibility of the predicted cell-type-specific interactions.

To prioritize regulators within these networks, we used PageRank, a network-centrality measure that ranks TFs by both their direct connectivity and the influence propagated to them through connected regulatory paths^24^. We chose this measure for two reasons: highly connected TFs may coordinate the regulation of many target genes, and PageRank additionally rewards regulators whose influence extends beyond their direct edge count through the broader network structure. We weighted each TF–gene edge by the gene-activity score derived from the single-cell ATAC-seq data, calculated PageRank separately for each retinal cell type, and converted the resulting scores to z-scores across cell types to identify cell-type-specific regulators (Fig. 5j). We further visualized the PageRank z-score profiles of the top ten cell-type-specific TFs from each retinal cell type to characterize regulator patterns across cell populations (Supplementary Fig. 4). The resulting rankings showed distinct regulator patterns across retinal populations. The cell-type-specific profiles recovered regulators with established roles in retinal identity, including NR2E3 in rod photoreceptors, which establishes rod identity and suppresses cone programs^25,26^; THRB in green cone photoreceptors, where it regulates cone subtype specification^27,28^; POU4F2/BRN3B in retinal ganglion cells, where it promotes differentiation and survival^29–31^; PROX1 in horizontal-cell genesis^32^; and ISL1 and VSX1 in bipolar-cell differentiation and visual signaling^33–35^. Thus, PageRank prioritized not only highly connected TFs but also regulators whose network influence was consistent with established cell-type-specific retinal programs.

In the example amacrine-cell network, the five highest-ranked TFs were RFX2, ZNF174, STAT4, ZNF75D and PAX6, which were connected to their predicted target genes (Fig. 5k). Several of these regulators have plausible biological relevance to retinal cell-state regulation. PAX6 is a well-established regulator of retinal development and neuronal differentiation, making its high ranking consistent with the specialized transcriptional programs of amacrine cells. RFX2 has been implicated in the regulation of cilia-associated and neuronal programs, whereas STAT4 is best known for its role in cytokine-responsive transcription and may reflect immune or inflammatory regulatory activity in retinal tissue. The zinc-finger proteins ZNF174 and ZNF75D are less well characterized in retinal biology; their high network centrality therefore identifies them as candidate regulators for further experimental investigation rather than established amacrine-cell regulators. Together, these analyses show that `s2fgrn` combines single-cell chromatin measurements with sequence-based enhancer attribution and network analysis to prioritize biologically interpretable, cell-type-resolved regulatory programs.

## Discussion

In this study, we developed RegBench and AlphaGemini to improve both the evaluation and deployment of genomic foundation models for regulatory genomics. RegBench provides a common framework for comparing sequence-to-function models and DNA language models across variant-effect prediction, causal-variant identification, enhancer–target gene prediction and MPRA activity prediction. Across these tasks, sequence-to-function models generally outperformed DNA language models, suggesting that direct supervision from functional genomic measurements produces sequence representations that transfer more effectively to regulatory-genomics applications. AlphaGenome achieved the strongest overall performance among the evaluated models, further supporting the value of multimodal functional supervision.

Our systematic E2G analyses also highlight that model performance depends not only on model architecture but also on the fine-tuning objective, target region and attribution method. Head-only fine-tuning and low-rank adaptation were more effective than full-model fine-tuning, indicating that preserving pretrained regulatory representations is important when adapting foundation models to new cellular contexts. Exonic RNA-seq and ATAC-seq signals provided effective targets for E2G prediction, whereas CAGE signals were less predictive in the evaluated settings. Gradient-based attribution methods generally outperformed ISM for prediction accuracy, although the relative computational advantage depended on the number of candidate enhancers and output tracks. These results emphasize that practical E2G inference requires joint optimization of the model, training target and attribution strategy rather than selection of a foundation model alone.

A major contribution of this work is the distillation of AlphaGenome into AlphaGemini 1 bp and AlphaGemini 128 bp. Both models retained most of the teacher model’s predictive performance while substantially reducing inference time and memory requirements. This reduction is particularly important for feature attribution, which is more computationally demanding than ordinary forward prediction and can exceed the memory capacity of commonly available GPUs for long genomic sequences. The two resolution-specific models also provide a practical trade-off between base-resolution analysis and computational efficiency. Although distillation necessarily limits the student models to the information represented by the teacher, the resulting models are sufficiently accurate and substantially more accessible for large-scale regulatory scoring and downstream GRN inference.

We further showed that AlphaGemini can support cell-type-resolved GRN inference from single-cell ATAC-seq or RNA-seq data. The `s2fgrn` workflow integrates sequence-based enhancer attribution, enhancer–gene prediction and motif-based TF binding inference into a unified network-construction procedure. In a mixed-cell-line multiome benchmark, `s2fgrn` achieved higher gene-level correlations with Hi-C contacts than SCENIC+ and produced predicted enhancer–gene links with higher Hi-C contact scores, despite returning more links on average. These results suggest that sequence-based functional modeling can improve the precision and coverage of regulatory-link prediction when combined with single-cell measurements. In the retinal cell atlas, the resulting networks recovered distinct cell-type-associated regulator rankings. The high ranking of PAX6 in the amacrine-cell network is consistent with its established role in retinal development, whereas the other highly ranked factors provide candidate regulators for future experimental validation.

Several limitations should be considered. First, the benchmark datasets represent a limited set of tissues, cell types and experimental assays, and model performance may differ in contexts that are not represented here. Second, Hi-C contact strength is an indirect measure of enhancer–gene regulation and should not be interpreted as a complete ground truth for functional regulatory links. The comparison with SCENIC+ therefore evaluates concordance with chromatin contact structure rather than definitive regulatory activity. Finally, AlphaGemini inherits the limitations of AlphaGenome and of the training data used for distillation, including incomplete representation of cellular contexts and regulatory mechanisms.

Future work could extend RegBench to additional species, tissues, perturbation assays and three-dimensional regulatory measurements. More comprehensive perturbational datasets would enable direct evaluation of cell-type-specific enhancer–gene links beyond Hi-C-based validation. The `s2fgrn` workflow could also be extended by incorporating chromatin conformation, TF occupancy and perturbation data jointly, as well as by modeling continuous cellular states rather than discrete cell types. More efficient attribution methods and additional distillation strategies may further reduce the cost of genome-scale inference. Together, RegBench, AlphaGemini and `s2fgrn` provide a foundation for evaluating genomic foundation models and applying them to scalable, cell-type-resolved regulatory-network reconstruction.

## Methods

### Overview of the benchmarking framework

RegBench is a modular framework designed to evaluate genomic foundation models across diverse downstream tasks through three integrated software packages. The first package, “regbench-data”, hosts curated fine-tuning and benchmarking datasets, including expression and chromatin accessibility quantitative trait loci (QTLs), experimentally validated enhancer–gene links, and massively parallel reporter assay (MPRA) experiments. Detailed descriptions of these datasets and experimental assays are provided in Supplementary Table 1.

The second package, “genomics-model-zoo”, houses the architectures and parameters for a variety of genomic foundation models. These models are broadly divided into two categories: DNA language models (DLMs) that learn sequence representations via self-supervised pretraining, and sequence-to-function (S2F) models that directly map DNA sequences to multimodal functional outputs. To ensure compatibility, this package includes universal adapters that standardize access to both model representations and predictions.

Finally, “regbench” serves as the core package to streamline the evaluation of these models on downstream tasks. It provides dedicated modules for data loading, sequence embedding extraction, model fine-tuning, feature attribution, and metric calculation. Ultimately, the package synthesizes these processes into standardized benchmarking results, facilitating direct and rigorous model comparison across four task families: QTL effect-size prediction, causal-variant identification, MPRA effect-size prediction and enhancer–target gene prediction.

### QTL effect-size prediction, causal-variant identification and MPRA activity prediction

For the tasks of QTL effect size prediction, causal variant identification and MPRA activity prediction, we aimed to predict the regulatory effect of a local region surrounding a variant or sequence. We first extracted sequence features using a masked pooling operation. This operation aggregated sequence embeddings over a task-specific region of interest: 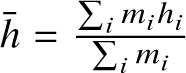, where

*h*_*i*_ is the sequence embedding at position *i* and *m*_*i*_ ∈ {0, 1} indicates whether position *i* falls within the target region. The pooled representation 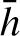 was then passed to a task-specific predictor. For variant prediction tasks in which reference and alternate sequences are available, this pooling was applied to both alleles, and their difference was defined as 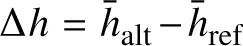. The allele-difference representation Δ*h* was input to a two-layer perceptron to predict the measured QTL effect size, to rank fine-mapped causal and non-causal variants, and to predict MPRA reporter activity.

### Model fine-tuning in enhancer–target gene prediction

For enhancer–target gene (E2G) prediction, we added a single extra linear layer to the model and trained it on genomic intervals with annotated gene-expression or chromatin-accessibility signals. We used a Poisson–multinomial objective that jointly evaluated the predicted track profiles and their total signal levels. Specifically, the loss combined a multinomial loss on normalized track profiles with a Poisson negative log-likelihood on total counts, weighted by 0.2. A small constant was added for numerical stability. Training was performed using the AdamW optimizer with a learning rate of 10^−6^; a linear warm-up was applied during the first 2,000 optimization steps, and gradients were clipped to stabilize training. The default batch size was 2, and the reported fine-tuning experiments were trained for three epochs.

### Candidate enhancer–gene link identification from fine-tuned models

After fine-tuning, the model was used to estimate the contribution of individual nucleotides to the selected model output. We evaluated multiple feature attribution approaches, including gradient × input, integrated gradients, DeepLIFT and in silico mutagenesis (ISM). Attribution analysis was performed in a 2-kb window centered on each candidate enhancer. The resulting scores were used to rank candidate enhancer–gene links and were compared with experimentally validated links.

### Training strategy for model fine-tuning and embedding-based evaluations

Unless noted otherwise, regression models were optimized with AdamW using a learning rate of 10^−4^ and a decoupled weight decay of 10^−4^; training minimized mean-squared error (MSE) with a default batch size of 16. Classification tasks were trained with the same optimization settings but a cross-entropy loss. Training ran for 100 epochs.

### AlphaGemini architecture and distillation setup

AlphaGenome served as the pre-trained teacher model to supervise two compact student models: AlphaGemini 1 bp and AlphaGemini 128 bp. Both student models utilize a Borzoi transformer backbone but differ in their resolution-specific output heads, designed for base-resolution variant scoring (1 bp) and binned activity modeling (128 bp). The heads consist of a linear projection mapping the backbone outputs to the corresponding teacher-track channels, followed by a Softplus activation.

During distillation, the students and the frozen teacher received identical 1,048,576-bp input DNA sequences. Both student branches distilled the same concatenated, resolution-specific scaled predictions from the teacher. The final distilled heads comprised 3,302 total tracks: 167 ATAC-seq, 667 RNA-seq, 546 CAGE, 305 DNase, and 1,617 transcription-factor binding tracks.

### Training data and augmentation during distillation

During training, input sequences were augmented using reverse complementation (*p* = 0.5) and independent base substitutions (*p* = 0.5). Substitutions were restricted to a central 196,608-bp interval and applied at a per-base mutation rate of 10^−4^, drawn randomly from the three alternative nucleotides. Neither shifting nor data augmentation was applied during validation.

### Optimization and loss for distillation

Model training followed a two-stage schedule: Phase 1 optimized only the newly initialized resolution-specific head while the Borzoi backbone remained frozen, and Phase 2 unfroze all parameters for end-to-end fine-tuning.

Distillation relied on a single objective function with an overall loss weight of 1.0 and no separate per-track weights. Output positions were grouped into eight segments. For each segment, the loss was calculated as the sum of a total-count Poisson term (weight 1.0) and a positional multinomial term (weight 5.0). Targets were clamped to non-negative values, utilizing an epsilon of 10^−7^ for numerical stability.

Models were optimized using AdamW with a learning rate of 10^−4^, *β* = (0.9, 0.999), and *ε* = 10^−8^. A weight decay of 0.01 was applied, excluding biases, normalization parameters, and tensors with fewer than two dimensions. The learning rate followed a cosine decay schedule with zero warm-up steps and a minimum learning-rate ratio of zero. Training was executed for 10 epochs using a micro-batch size of 1 with four gradient accumulation steps (effective batch size 4), and gradients were clipped at a norm of 1.0.

### Preprocessing of single-cell ATAC-seq and RNA-seq data

The raw fastq files were processed using our in-house pipeline (precellar: https://github.com/regulatory-genomics/precellar) to generate fragment files and gene count matrices. Gene count matrices were analyzed using Scanpy^36^ to filter low-quality cells, normalize counts, and identify highly variable genes. Cell embedding and clustering were performed using `tl.spectral` and `tl.leiden` functions from SnapATAC2^37^. Cell annotations were assigned based on known marker genes. The processed data were then used to generate cell-type-specific genomic coverage tracks using SnapATAC2 for downstream analysis.

### Gene regulatory network inference workflow

Cell-type-level chromatin accessibility or gene-expression tracks were used to fine-tune AlphaGemini, yielding sequence-based regulatory signals at cell-type resolution. Candidate enhancer–gene links were identified from gradient × input attribution or FastISM scores. Prediction windows were constructed by clustering protein-coding genes (GENCODE v41) whose TSSs lie within 204,800 bp of one another; each window spanned ±524,288 bp around the cluster center and was shared by all genes assigned to it. For each candidate enhancer, TF binding was predicted by scanning motif instances using SnapATAC2’s `tl.add_tf_binding` function with the CisBP motif collection^38^, and “TF->enhancer->gene” tri-partite graphs were assembled by connecting enhancer–gene and TF–enhancer links.

### Benchmarking enhancer–gene predictions against SCENIC+

To benchmark the enhancer–gene predictions of `s2fgrn` and SCENIC+, we selected cell lines with matched Hi-C data available from the ENCODE project. Peak midpoints and gene TSSs (for SCENIC+ pairs, taken from the benchmark when available and otherwise from GENCODE v41) were assigned to 5-kb bins, and the Hi-C contact strength of each peak–gene pair was read from the corresponding entry of the observed, VC-normalized 5-kb contact matrix. For gene-level validation, we restricted the analysis to peaks shared by both methods, grouped links by gene, retained genes linked to more than three enhancers, and computed the Pearson’s correlation between predicted interaction scores and Hi-C contact scores. Pair-level analysis compared Hi-C contact-score distributions across all predicted peak–gene pairs.

### Selection between gradient × input and FastISM

For single-cell GRN inference, we selected the attribution method with the lower estimated runtime. A single gradient × input pass scores all candidate enhancers in a gene-centered prediction window but must be repeated for every cell type, giving *T*_GI_ = *N*_gene_*N*_cell_*t*_GI,gene_. FastISM instead scores one enhancer–gene pair across all cell types per perturbation, giving *T*_FastISM_ = *N*_pair_*t*_FastISM,pair_; it avoids recomputing the full convolutional representation by inserting only the affected local bins into a cached reference output. We measured the unit costs in advance, inferred *N*_pair_ from peak positions and TSS annotations, and recommended the faster method for a given set of peaks and cell types.

### Application to the human retinal atlas

For the retinal analysis, we used the single-cell atlas reported in^23^. Because `s2fgrn` can operate on single-cell ATAC-seq data alone, retinal GRNs were inferred exclusively from ATAC-seq measurements, using gradient × input for enhancer–gene links and SnapATAC2 with the CisBP motif collection for TF– enhancer links. Each gene–TF edge was weighted by the gene-activity score calculated from the single-cell ATAC-seq data. PageRank (damping *α* = 0.85, tolerance 10^−12^, maximum 1,000 iterations) was computed per cell type and converted to z-scores across cell types to identify cell-type-enriched TFs; the five TFs with the highest cell-type-specific PageRank scores were selected for the example network visualization.

### Cell line mixture preparation and single-cell multiome sequencing

Eight cell lines (A549, GM12878, H1, HeLa, HepG2, HUVEC, K562 and HEK293) were obtained from Xiamen Immocell Biotechnology and tested negative for mycoplasma contamination. They are equally mixed together and single-cell ATAC+RNA multiome libraries were generated using the SeekOne® DD Single Cell Multiome Amplification Kit (ATAC + RNA) V1.0 (SeekOne, K02901-08).

### Runtime, memory and evaluation reporting

We evaluated the computational efficiency of AlphaGenome, AlphaGemini (1 bp and 128 bp), and Borzoi by measuring forward-inference time, attribution time, and peak memory on 0.5-Mb and 1-Mb sequences. To ensure standardized comparisons, all profiling used matched input lengths and identical task interfaces. All measurements were performed on an NVIDIA A800 GPU (80 GB) by running one forward and backward pass for a single sample after a warm-up period. We report forward and attribution times in milliseconds per iteration, with attribution time additionally expressed as seconds per gene-equivalent. Peak memory was tracked separately for inference and attribution.

## Data availability

The benchmark datasets analyzed in this study, including the QTL (caQTL, dsQTL, bQTL and eQTL), CRISPR-based enhancer–gene and MPRA datasets, were compiled from previously published studies and are available from the original publications (detailed descriptions are provided in Supplementary Table 1). The human retinal single-cell atlas was obtained from a published study^23^. Reference resources, including the hg38 genome assembly, GENCODE v41 gene annotations and ENCODE RNA-seq and Hi-C data, are publicly available from the GENCODE and ENCODE portals. The mixed-cell-line single-cell multiome dataset generated in this study will be made publicly available upon publication. All remaining data are available from the corresponding author upon reasonable request.

## Code availability

All software and analysis code developed in this study are open-source and available on GitHub: regbench (https://github.com/regulatory-genomics/regbench), regbench-data (https://github.com/regulatory-genomics/regbench_data), genomics-model-zoo (https://github.com/regulatory-genomics/genomics-model-zoo), and s2f-grn (https://github.com/regulatory-genomics/s2fgrn).

## Acknowledgements

We thank the High-Performance Computing Center of Westlake University for providing the bioinformatics computing and analysis platform. This work was supported by National Natural Science Foundation of China grant (32541008, to K.Z.), National Key Research and Development Program of China grant (2024YFF1207500, to K.Z.), and the Westlake Laboratory of Life Sciences and Biomedicine (to K.Z.).

## Author contributions

Conceptualization: B.L. and K.Z.; methodology: B.L.; software: B.L. and K.Z.; investigation: B.L. and K.Z.; writing— original draft: B.L. and K.Z.; writing—review and editing:

B.L. and K.Z.; funding acquisition: K.Z.

## Ethics declaration

Not applicable.

## Supplementary Note 1: Supplementary Material

**Supplementary Table 1** | **Benchmark datasets and resources**. Summary of the datasets and experimental resources used in RegBench. The table reports the benchmark task, experimental assay, dataset or resource, biosample, ancestry where applicable, prediction task and source DOI. The datasets comprise quantitative effect-size prediction, causal-variant identification, enhancer–gene target prediction and MPRA effect-size prediction tasks.

**Supplementary Table 2** | **Benchmark performance across genomic foundation models**. Performance on effect-size prediction, causal-versus-non-causal variant classification and MPRA effect-size prediction tasks. For each dataset, the table reports the number of test samples and the corresponding model performance, with Pearson’s correlation used for regression tasks and area under the precision–recall curve (PRAUC) used for causal-variant classification. Models include Evo2, GENERator, HyenaDNA, Caduceus, NTv3, Enformer, Borzoi and AlphaGenome.

**Supplementary Table 3** | **QTL effect-size predictions underlying Fig. 2b**. Observed and model-predicted effect sizes for the African caQTL, European caQTL, Microglia caQTL, SMC caQTL, SPI1 bQTL and Yoruba dsQTL datasets, with one dataset per worksheet. Each row reports a test-record identifier (`row_id`), the measured effect size (`true`) and model-specific predictions (`*_pred`). These values underlie the Pearson correlation comparisons in Fig. 2b.

**Supplementary Table 4** | **Causal-variant predictions underlying Fig. 2d**. Observed binary labels and model-predicted scores for causal-versus-non-causal variant classification in the African caQTL, European caQTL and Yoruba dsQTL datasets, with one dataset per worksheet. Each row reports a test-record identifier (`row_id`), the observed class label (`true`) and model-specific prediction scores (`*_pred`). These values underlie the PRAUC comparisons in Fig. 2d.

**Supplementary Table 5** | **Whole-blood eQTL classification predictions underlying Fig. 2e**. Observed binary labels and model-predicted scores for causal-versus-non-causal eQTL classification in whole blood. The `Whole_Blood` worksheet reports a test-record identifier (`row_id`), the observed class label (`true`) and model-specific prediction scores (`*_pred`). These values underlie the receiver operating characteristic curves and AUROC comparisons in Fig. 2e.

**Supplementary Table 6** | **MPRA effect-size predictions underlying Fig. 2f**. Observed and model-predicted MPRA effect sizes in HepG2, K562 and WTC11 cells, with one cell line per worksheet. Each row reports a test-record identifier (`row_id`), the experimentally measured effect size (`true`) and model-specific predictions (`*_pred`). These values underlie the Pearson correlation comparisons in Fig. 2f.

**Supplementary Table 7** | **Distance-stratified enhancer–gene prediction performance for Fig. 3f**. pRAUC values for AlphaGenome, Borzoi and Enformer across K562, WTC11 and astrocyte datasets, stratified by the absolute distance between enhancer midpoint and gene TSS. The table reports the number of valid test elements and positive examples for each cell type, model and distance interval. The overall rows summarize the full valid set. Distance intervals are defined as 0–10 kb, 10–98 kb, 98–262 kb and 262–524 kb. Zero entries for unavailable model–distance combinations are plotting placeholders for missing values and should not be interpreted as measured pRAUC values.

**Supplementary Table 8** | **Additional benchmark results for AlphaGemini and resource requirements**. The workbook contains three sheets. The `Enhancer_pRAUC_overlap` sheet reports distance-stratified enhancer–gene prediction pRAUC values, the number of test elements and the number of positive examples for AlphaGemini with 1-bp and 128-bp outputs and for Borzoi in K562, WTC11 and astrocyte datasets. The `QTL_Pearson` sheet reports Pearson’s correlations and sample sizes for AlphaGenome, AlphaGemini and Borzoi on caQTL, bQTL and dsQTL effect-size prediction tasks. The `Resource` sheet reports forward-prediction time, FLOPs, peak memory, attribution time and attribution memory at 0.5-Mb and 1-Mb sequence lengths, together with the measurement status.

**Supplementary Fig 1.**
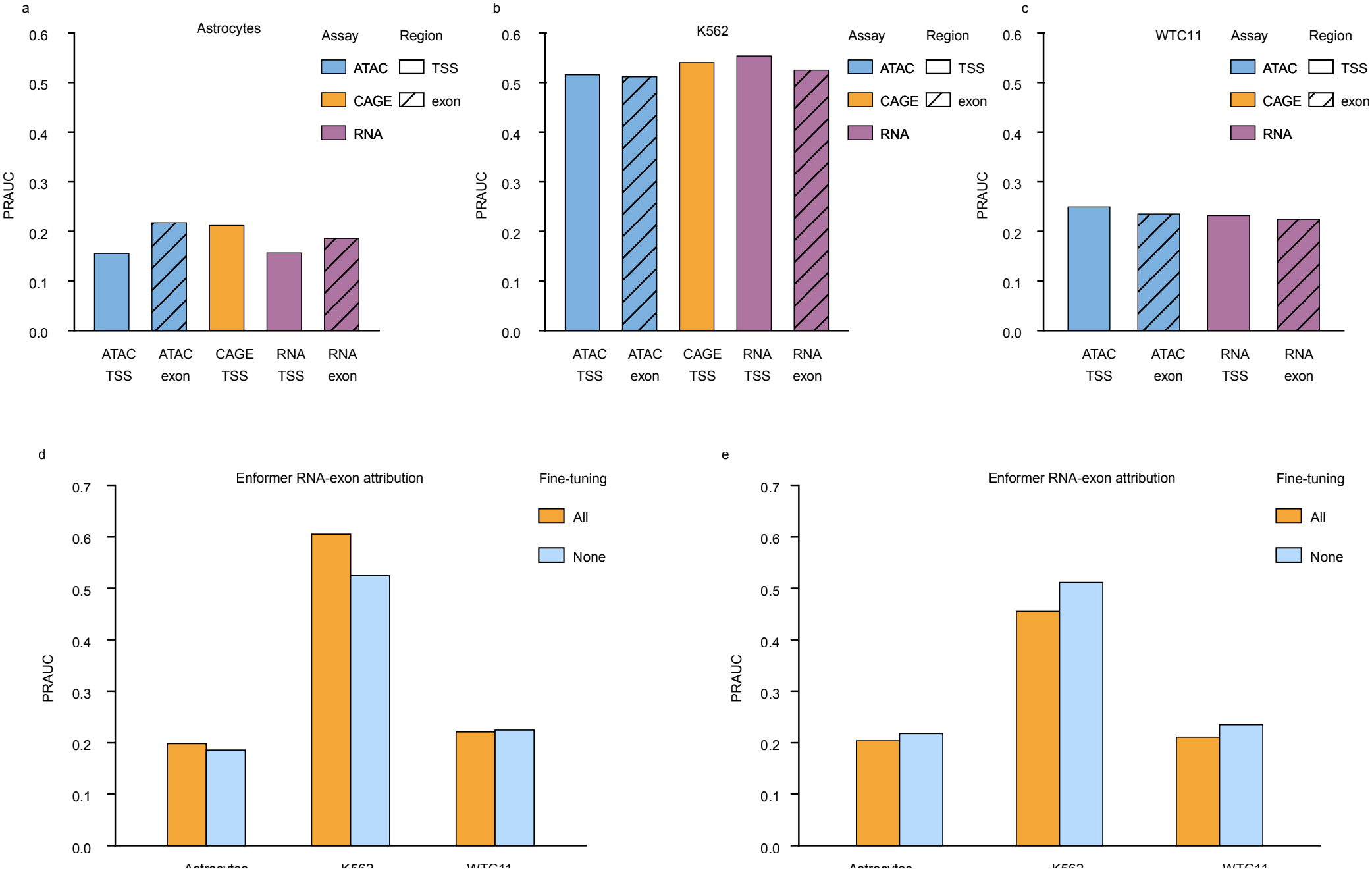
Evaluation of assay, target-region and fine-tuning choices for enhancer–gene prediction using Enformer. **a**, Enformer PRAUC for enhancer–gene prediction in astrocytes across ATAC-seq–TSS, ATAC-seq–exon, CAGE–TSS, RNA-seq–TSS and RNA-seq–exon combinations. **b**, Enformer PRAUC for enhancer–gene prediction in K562 across ATAC-seq–TSS, ATAC-seq–exon, CAGE–TSS, RNA-seq–TSS and RNA-seq–exon combinations. **c**, Enformer PRAUC for enhancer–gene prediction in WTC11 across ATAC-seq–TSS, ATAC-seq–exon, RNA-seq–TSS and RNA-seq–exon combinations. **d**, PRAUC for enhancer–gene prediction using Enformer RNA-seq–exon attribution across astrocytes, K562 and WTC11, comparing fine-tuning of all model parameters (All) with no fine-tuning (None). **e**, PRAUC for enhancer–gene prediction using Enformer ATAC-seq–exon attribution across astrocytes, K562 and WTC11, comparing fine-tuning of all model parameters (All) with no fine-tuning (None).

**Supplementary Fig 2.**
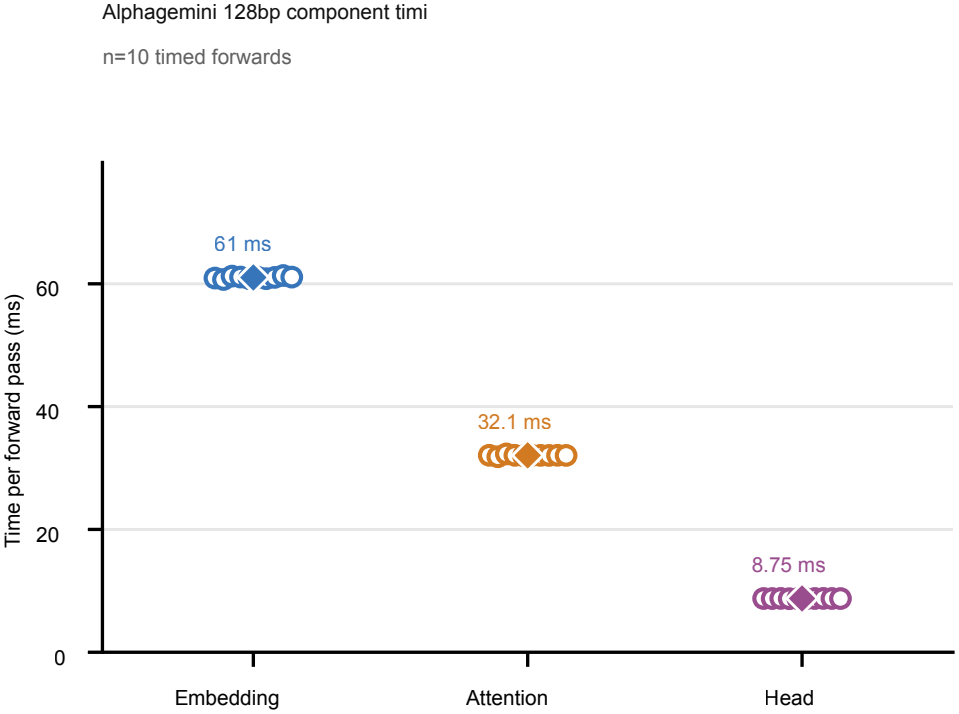
Component-wise decomposition of AlphaGemini forward-pass time. Forward-inference time was measured separately for the embedding, attention and prediction-head components of AlphaGemini 128bp using 10 timed forward passes. The mean times were 61.0 ms for embedding, 32.1 ms for attention and 8.75 ms for the prediction head.

**Supplementary Fig 3.**
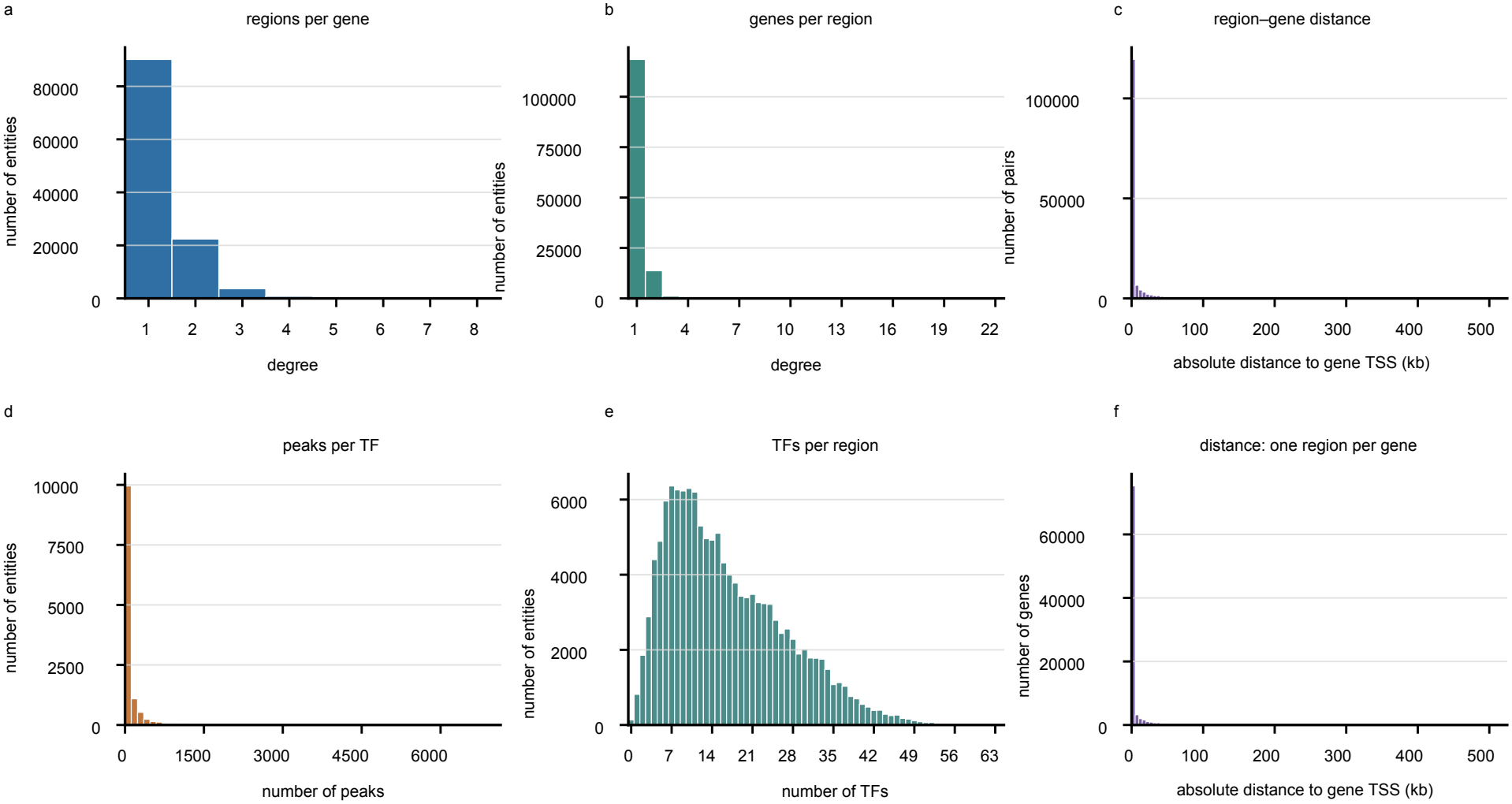
Topological properties of the retinal gene regulatory networks inferred by s2fgrn. **a**, Distribution of the number of genomic regions linked to each gene. **b**, Distribution of the number of genes linked to each genomic region. **c**, Distribution of the absolute distance between linked genomic regions and gene TSSs. **d**, Distribution of the number of peaks bound by each TF. **e**, Distribution of the number of TFs predicted to bind each genomic region. **f**, Distribution of the absolute region–TSS distance for genes linked to exactly one genomic region.

**Supplementary Fig 4.**
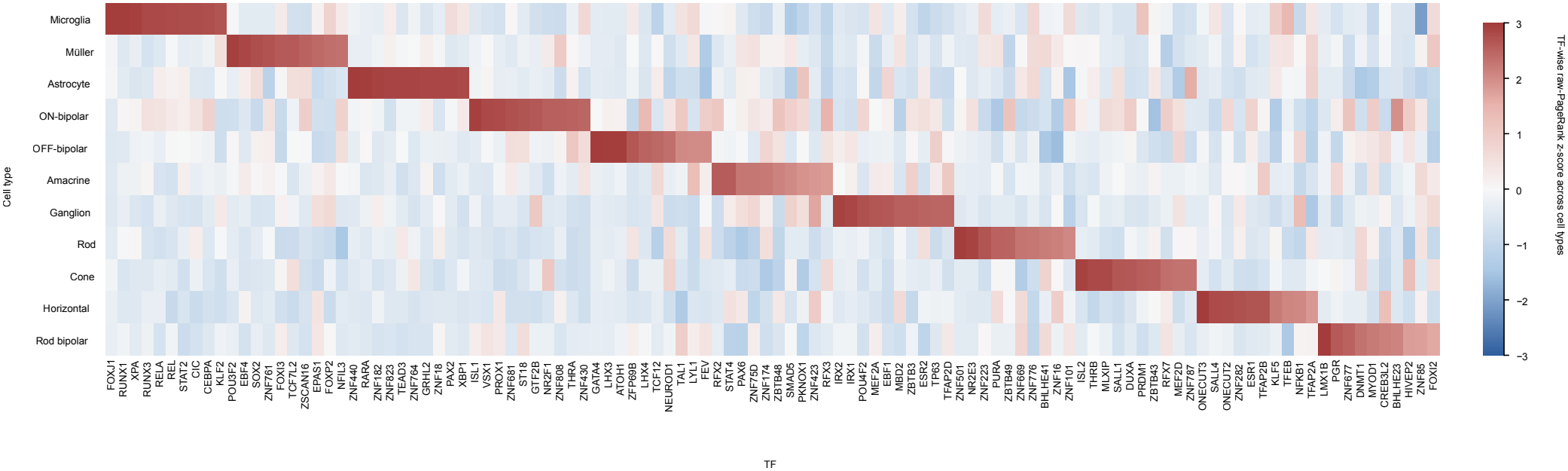
Cell-type-specific PageRank profiles for the retinal regulatory networks. Heatmap showing the union of the top ten cell-type-specific TFs identified by PageRank across the retinal cell types. Rows represent retinal cell types and columns represent TFs; colour indicates the TF-wise raw PageRank z-score across cell types, with higher values indicating stronger cell-type-specific network centrality. The heatmap provides the complete top-ten ranking context underlying the top-five TF selections shown in the main-text network example.

